# Explainable multi-omics integration using SHAPTrack distinguishes metabolite-mediated and metabolite-masked genetic effects on LDL cholesterol

**DOI:** 10.64898/2026.12.07.772116

**Authors:** Yifei Hu, Ruiyuan Zhang, Yizhuo Liu, Mingyue Li, Tanika N. Kelly, Tao Wang, Guanghua Xiao, Jing Chen, Jiang He, Changwei Li

## Abstract

Multi-omics data can reveal disease mechanisms and gene-environment interactions (G×Es), but scalable methods that distinguish directional inter-omics relationships are limited. We developed SHAPTrack, a two-stage explainable machine learning framework based on XGBoost and SHapley Additive exPlanations (SHAP). A genomics-only model built from single-nucleotide polymorphisms (SNPs) is compared with a joint model that adds metabolomic data. By tracking how much of each SNP’s SHAP importance is retained in the joint model, SNPs losing importance are inferred to act through metabolites, whereas gaining SNPs may carry effects masked by, or interacting with, metabolites. We applied SHAPTrack to 59,091 SNPs and 1,257 metabolites from 8,953 participants in the Canadian Longitudinal Study on Aging to study low-density lipoprotein cholesterol (LDL-C), using 20 repeated training-test splits and Global Lipids Genetics Consortium (GLGC) results to define established loci. The genomics-only and joint models explained 12.3% and 63.4% of held-out LDL-C variance, respectively. Of 88 consistently selected GLGC genome-wide significant SNPs, 26 lost and 10 gained importance. Losing SNPs had a larger proportion of their LDL-C association mediated by the metabolome than other established SNPs (73% vs. 53%, p = 4.7 × 10⁻⁶), including variants at *FADS1*, *TRIB1*, *DOCK7*, and *LDLR*; the *FADS1* variant rs174559 showed opposing indirect effects through arachidonate-containing and dihomo-γ-linolenoyl lipids, consistent with altered Δ5-desaturase activity. Gaining SNPs included two *CETP*-region variants whose direct effects were partly masked by opposite indirect effects through plasmalogens and other phospholipids. SHAPTrack provides a scalable, interpretable framework for prioritizing mediated and masked genetic effects in multi-omics data.

## Introduction

With advances in omics profiling technologies, multi-omics data reflecting diverse dimensions of human health have become widely available in large population-based studies. These data provide a comprehensive view of how upstream genetic variation influences human health through downstream molecular processes, while also capturing biological responses to environmental exposures. Consequently, multi-omics data offer unprecedented opportunities to elucidate disease mechanisms and gene-environment interactions (G×Es). Traditional mediation analyses have helped to discover molecular pathways linking individual genetic variants to health-related traits, whereas genome-wide G×E analyses have uncovered novel genomic loci whose effects manifest only under specific environmental conditions and would otherwise be missed by conventional marginal-effect analyses.^1–4^ However, integrating high-dimensional multi-omics data poses substantial computational and methodological challenges. For instance, examining pairwise associations between 10 million genetic variants and 1,500 metabolites would require approximately 15 billion pairwise tests using conventional approaches. Existing multi-omics integration methods, including sparse canonical correlation analysis,^5^ multi-omics factor analysis,^6^ and kernel-based methods,^7^ have advanced the field but primarily focus on identifying shared patterns of variation across omics layers rather than elucidating the directionality of inter-omics relationships. Thus, scalable computational approaches capable of efficiently integrating high-dimensional multi-omics data to identify directional molecular pathways underlying genetic effects and G×Es on health-related traits are needed.

Explainable machine learning methods, such as extreme gradient boosting (XGBoost),^8^ a tree-based machine learning algorithm, coupled with SHapley Additive exPlanations (SHAP),^9^ provide a scalable and interpretable framework for modeling complex, non-linear relationships across high-dimensional feature spaces. Importantly, these methods enable the quantification of individual feature contributions to model predictions and the assessment of how these contributions change as additional omics layers are incorporated. These capabilities make XGBoost and SHAP particularly promising for multi-omics data integration and for identifying potential directional relationships among omics layers. Furthermore, XGBoost can capture G×Es through its hierarchical tree structures and conditional feature splits without requiring pre-specification of interaction terms. For example, if the contribution of a genetic variant to model predictions varies according to the levels of an exposure-related molecular feature, this pattern may indicate that the genetic association with the outcome is modified by environmental exposure, providing a basis for identifying potential G×Es.

In this study, we developed **SHAPTrack**, a novel two-stage explainable machine learning framework that integrates genomic and metabolomic data through systematic tracking of genetic feature importance using XGBoost and SHAP. In the first stage, we constructed a genomics-only model to predict a health-related trait using genome-wide genetic variants. In the second stage, we incorporated metabolomics data to generate a joint multi-omics model and systematically tracked changes in the SHAP-based importance of genetic features between the two models. This feature-tracking strategy enables the identification of genetic variants whose predictive contributions are altered by the introduction of downstream molecular information, providing insights into potential biological pathways underlying genetic effects. Specifically, variants that exhibited reduced importance after metabolomics integration were hypothesized to influence the trait through downstream metabolic pathways, as metabolites may capture molecular processes that mediate genetic effects and are more directly associated with the trait. In contrast, variants that gained importance were hypothesized to act through counteracting metabolic pathways or interact with environmental exposures reflected in metabolomic profiles. By tracking how genetic feature contributions change across successive omics integration stages, SHAPTrack offers a novel strategy for prioritizing candidate molecular mediators and uncovering potential G×Es.

We applied SHAPTrack to investigate the molecular mechanisms underlying low-density lipoprotein cholesterol (LDL-C) regulation using multi-omics data from 8,953 participants in the Canadian Longitudinal Study on Aging (CLSA).^10^ Although LDL-C is highly heritable,^11^ currently identified genomic loci explain only a portion of its heritability,^12^ and very few studies have examined LDL-C using an integrative multi-omics approach. LDL-C is also the major target for the prevention and treatment of atherosclerotic cardiovascular disease.^13,14^ Although effective LDL-C lowering medicines exist, adverse reactions and inadequate treatment responses in some patients underscore the need for new therapeutic targets.^15–18^ These considerations make LDL-C a particularly suitable trait for evaluating SHAPTrack. In addition, findings from large genome-wide association studies (GWAS), such as those conducted by the Global Lipids Genetics Consortium (GLGC; n ≈ 1.6 million),^19^ provide an external benchmark for evaluating the relevance of genetic variants prioritized by SHAPTrack. To minimize overfitting and information leakage, we restricted all outcome-informed procedures, including feature selection and model tuning, to the training data within each of 20 repeated data splits.^20,21^

SHAPTrack revealed distinct changes in the importance of established LDL-C loci following metabolomics integration. The reduced importance of variants at the *FADS1*-*FADS2* locus suggested that their associations with LDL-C may be partly mediated by arachidonate-containing lipids, consistent with the known role of this locus in Δ5-desaturase activity.^22,23^ In contrast, the increased importance of variants in the *CETP* region suggested that their associations with LDL-C may involve counteracting metabolic pathways. SHAPTrack also identified potential interactions between variants in the *LPA* gene and glucose on LDL-C. Several genes prioritized by SHAPTrack have not been reported in previous GWAS of LDL-C but showed relevance to lipid metabolism in published functional studies. Collectively, these findings illustrate how tracking changes in feature importance across omics layers can help explain the associations of established genetic loci with LDL-C, identify potential gene-metabolite interactions, and prioritize genes that may have been overlooked by conventional GWAS.

## Material and methods

### Study population and data preparation

This study used data from 8,953 CLSA participants with available genome-wide genotypes, untargeted plasma metabolomics, medication use, and LDL-C. All participants self-reported White ancestry, and 95.9% belonged to the main European cluster of the CLSA genetic principal component analysis. Using the CLSA kinship estimates, 410 participants belonged to 196 families (182 pairs and 14 larger groups); members of a family were always kept in the same partition in every data split and cross-validation (CV) fold. Age, sex and the first 10 genetic principal components (PCs) were used as covariates.

The Institutional Review Board (IRB) at the University of Texas Southwestern Medical Center determined that the current study did not meet the definition of human subjects research and therefore did not require IRB approval.

Genome-wide genotypes were imputed to the Trans-Omics for Precision Medicine (TOPMed) Program reference panel; genomic positions are reported on GRCh38. Candidate SNPs were selected by a GWAS of medication-adjusted LDL-C in the analysis participants using PLINK 2.0,^24^ while adjusting for age, sex, lipid-lowering medication status and the first three genetic principal components (PC1–PC3). We retained SNPs with minor allele frequency (MAF) ≥ 1% and p ≤ 0.05 followed by clumping at r² < 0.1 within 250 kb regions, which yielded 59,091 index SNPs. In the analysis sample, the median MAF of these SNPs was 3.1% and the median imputation quality (R^2^) was 0.97.

A total of 1,257 plasma metabolites were profiled using an untargeted approach by Metabolon, Inc. Missing values were imputed with the minimum detection limit for each metabolite, and four metabolites with variance below 1 × 10⁻⁸ were removed, resulting in 1,253 metabolites for modeling. For regression analyses, metabolite values were natural log transformed and standardized to zero mean and unit variance.

In CLSA, LDL-C was derived using the Friedewald equation.^25^ To account for the effect of lipid-lowering medications, we adjusted LDL-C levels following a protocol developed by the Cohorts for Heart and Aging Research in Genomic Epidemiology (CHARGE) Gene-Lifestyle Interactions Working Group.^26^ Specifically, for the 2,532 participants reporting use of lipid-lowering medication, total cholesterol (TC) was adjusted as TC/0.8, and the adjusted TC was used to estimate LDL-C using the Friedewald equation, with all lipids in mg/dL:^25^

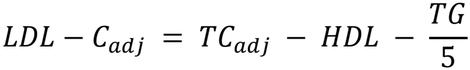

The median adjusted LDL-C was 119.5 mg/dL (SD 34.5).

### Repeated data splitting

The CLSA dataset was partitioned 20 times, with random seeds fixed in advance, into a training set (60%) and a held-out test set (40%), keeping participants from the same family together. In every split, LDL-C was regressed on age, sex and PC1–PC10 in the training set, the fitted coefficients were applied to both sets, and the residuals were standardized with the training mean and standard deviation. These covariate-adjusted, standardized residuals were the outcome of all machine learning models. Feature pre-selection, early stopping and model fitting were all performed within the training set, and model performance was evaluated using the coefficient of determination (R²) on the held-out test set, summarized over the 20 splits.

### Conceptual framework of the modeling strategy

As shown in **Figure 1**, we first developed a genomics-only model using SNPs showing nominal associations (p < 0.05) with LDL-C. We hypothesized that the top-ranked SNPs in this model would include key variants involved in lipid regulation. We then added untargeted metabolomics data to the genomics-only model to develop a joint multi-omics model. Changes in SNP importance represented by SHAP value between the two models were systematically evaluated. We hypothesized that SNPs whose importance decreased in the joint model may influence LDL-C through downstream endogenous metabolites, while the corresponding metabolites would emerge as important features in the joint model. Mediation analyses were performed on these SNPs to identify the corresponding metabolites. In contrast, SNPs whose importance increased in the joint model may act through counteracting metabolic pathways^27^ or interact with environmental exposures reflected in metabolomic profiles. These SNPs were investigated with suppression-type mediation and SNP-metabolite interaction analyses.

**Figure 1.**
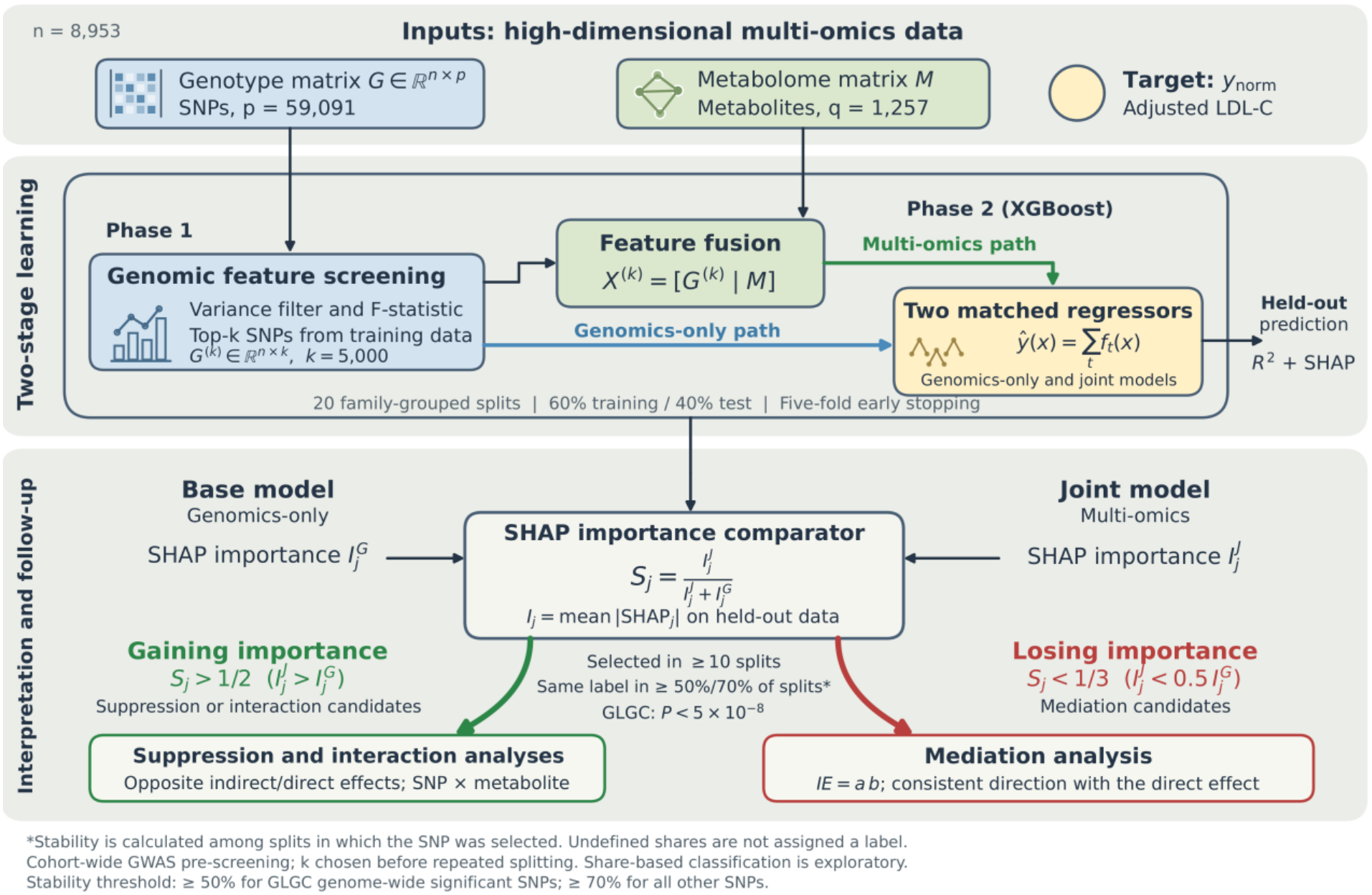
Two-stage explainable machine learning framework for integrating genomic and metabolomic data in the prediction of LDL cholesterol. The upper panel shows the data processing and model training pipeline, run within the training set of each of 20 data splits; the lower panel shows the importance dynamics analysis used to classify SNPs as gaining or losing importance upon metabolomic integration, and the corresponding downstream analyses. SHAP, SHapley Additive exPlanations; LDL-C, low-density lipoprotein cholesterol; SNP, single-nucleotide polymorphism.

### Pre-selection of genomic features

Given the high dimensionality of the genomic feature space, a univariate pre-screening step was applied within the training set of each split. SNPs with variance above 1 × 10⁻⁸ were ranked by the F-statistic from a univariate linear regression against the standardized LDL-C residual using *f_regression* and *scikit-learn*, and the top *k* SNPs were retained. The value of *k* was selected by nested CV (see below) from k ∈ {500, 1,000, 2,000, 3,000, 5,000}.

### Model development

Two complementary XGBoost regression models were trained to disentangle the contributions of genomic and metabolomic features to LDL-C prediction:

1. **Genomics-only model**: trained on the pre-selected top-*k* SNPs.
2. **Joint multi-omics model**: trained on the pre-selected top-*k* SNPs together with all 1,253 metabolomic features.

Both models used regularized gradient-boosted trees (XGBoost 2.1.4; squared-error objective, learning rate 0.05, maximum depth 4, row subsampling 0.9, column subsampling 0.9 per tree and 0.8 per node, minimum child weight 5, minimum split loss 0.2, L1 and L2 penalties 1 and 5, histogram tree method). The number of trees was chosen by early stopping within the training set: the training set was divided into five family-grouped folds; in each fold, the residualization and SNP pre-selection were re-estimated on the other four folds and boosting stopped after 100 rounds without improvement on the held-out fold (maximum 2,000 trees). The final models were fitted on the whole training set with the mean of the five stopping points plus one tree. The test set was never used for early stopping.

### Nested CV for hyperparameter selection

The number of pre-selected SNPs (*k*) was selected once, before the repeated splits, by nested CV (three family-grouped outer folds, two inner folds). Pre-selection was re-estimated within every inner training fold, and early stopping used a validation slice of the inner training data, never the fold being scored. The pre-specified rule was to keep *k* = 3,000 if the inner-CV R² curve was flat within one standard deviation and otherwise to use the *k* with the highest mean inner-CV R². We report the inner- and outer-fold R².

### Feature importance via SHAP

To quantify the contribution of individual features, SHAP values were computed for both the genomics-only and joint multi-omics models using *shap.TreeExplainer*^28^, a path-dependent algorithm. SHAP values were calculated on the held-out test set of each split, and per-feature importance was summarized as the mean absolute SHAP value across all test samples:

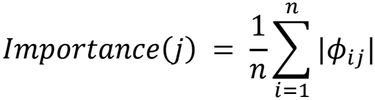

where *φ*_ij_ is the SHAP value for feature *j* in sample *i*, and *n* is the number of test samples.

## Identification of SNPs with altered importance

For each split and each pre-selected SNP *j*, we computed the share of the SNP’s importance contributed by the joint model,

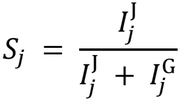

where *I*_j_^G^ and *I*_j_^J^ are the SNP’s mean absolute SHAP values in the genomics-only and joint models. *S*_j_ = 1/2 corresponds to equal importance in both models, and *S*_j_ is undefined when the SNP was used by neither model. Unlike rank-based measures, *S*_j_ does not depend on how many other SNPs lose importance, which matters because the importance of most pre-selected SNPs collapses once metabolites enter the model (see Results). Within a split, a SNP was labeled losing if *S*_j_ < 1/3 (joint-model importance less than half of its genomics-only importance) and gaining if *S*_j_ > 1/2 (joint-model importance higher than its genomics-only importance). Across the 20 splits, a SNP was eligible if it was pre-selected in at least 10 splits, and received a final label if it had the same label in at least 50% (established SNPs, defined below) or 70% (all other SNPs) of the splits in which it was selected. Sensitivity analyses used a less strict losing threshold (*S*_j_ < 3/7, i.e., a joint/genomics importance ratio below 0.75), and models in which early stopping used a single validation set (20% of the training set).

The analysis plan specified a rank-based rule: a SNP’s change in rank among the pre-selected SNPs at or beyond the 1st or 99th percentile of the split, a top-300 rank requirement, and a 70% stability threshold.

SNPs with altered importance were divided into two groups for distinct downstream analyses:

- **Losing importance SNPs** were subjected to **mediation analysis**, based on the hypothesis that endogenous metabolites mediate the association of a SNP with LDL-C, such that controlling for the metabolites in the joint multi-omics model absorbs part or most of the SNP’s contribution, thereby reducing its apparent importance.
- **Gaining importance SNPs** were subjected to **suppression-type mediation and interaction analyses**, based on the hypothesis that these SNPs act through counteracting metabolic pathways^27^ or only associate with LDL-C under certain environmental exposures (G×Es). Such pathways and G×Es can be captured by the regularized gradient-boosted trees in XGBoost, revealing the importance of these SNPs.

### Annotation with GLGC

Based on genomic control-corrected summary statistics reported by the GLGC 2021 multi-ancestry LDL-C GWAS meta-analysis,^19^ SNPs were labeled as established (p < 5 × 10⁻⁸), suggestive (5 × 10⁻⁸ ≤ p < 0.05) or unsupported (p ≥ 0.05). We first focused on established SNPs to evaluate the likelihood of such SNPs being identified as important and how their importance moved across models. Suggestive and unsupported SNPs were analyzed as a secondary set to evaluate whether our strategy can be used to identify additional novel loci.

### Mediation analysis

For losing importance SNPs, we performed a mediation scan across all 1,253 testable metabolites as candidate mediators, using all participants, medication-adjusted LDL-C (mg/dL) as the outcome, and adjusting every model for age, sex and PC1–PC10 (**C**). For each SNP-metabolite pair, three ordinary least squares (OLS) models were fitted following the Baron–Kenny causal-steps framework:^29^

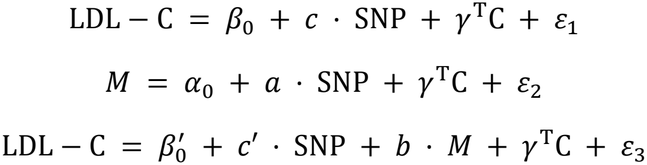

where *c* is the total effect of the SNP on LDL-C, *a* is the effect of the SNP on the metabolite, *b* is the effect of the metabolite on LDL-C after controlling for the SNP, and *c′* is the direct effect of the SNP on LDL-C. The indirect effect (*IE*) was estimated as the product of coefficients, which equals *c* − *c′*, and its statistical significance was assessed using the **Sobel test**,^30^ with the standard error approximated as:

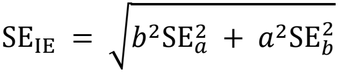

and a two-sided p-value was derived from the standard normal distribution of *IE*/*SE*_IE_. A metabolite was classified as a consistent mediator when *IE* and *c′* had the same sign (part of the total effect runs through the metabolite), and as a suppressor when they had opposite signs and |*c′*| > |*c*| (the metabolite masks part of the direct effect).^27^ Multiple testing was controlled by Bonferroni correction within each SNP (p < 0.05/1,257) and by Benjamini–Hochberg false discovery rate (FDR)^31^ across all tests of an analysis; both are reported. The same scan was run for all established SNPs, so that losing and gaining SNPs could be compared with established SNPs that were not classified.

To summarize mediation by the metabolome as a whole, we built a metabolomic LDL-C score by ridge regression of LDL-C on the 1,253 metabolites, cross-fitted over five family-grouped folds so that each participant’s score came from a model not trained on that participant (out-of-fold R² = 0.65). The proportion of each SNP’s total effect mediated by the score, *a*·*b*/*c*, was estimated with the models above, using the score as *M*.

### Gene–metabolite interaction testing

For gaining importance SNPs, we performed the same mediation analyses as described above to identify counteracting pathways and assessed interactions between the SNPs and each of the 1,253 metabolites on LDL-C using OLS regression implemented in *statsmodels*:

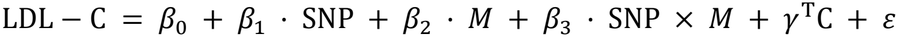

The interaction coefficient *β*_3_ and its p-value were used to evaluate statistical significance, with Bonferroni correction within each SNP and FDR control across all tests of the analyses. To further reduce confounding due to interactions among covariates and influence of extreme values in metabolites, each interaction passing Bonferroni correction was refitted with covariate × SNP and covariate × metabolite terms, with heteroscedasticity-consistent (HC3) standard errors,^32^ and after excluding the top and bottom 1% of the metabolite distribution.

All analyses were conducted in Python 3.9 (xgboost 2.1.4, shap 0.48.0, scikit-learn 1.6.1, statsmodels 0.14.5). The code, including tests verifying that no test-set information enters pre-selection, residualization or early stopping, is available on GitHub (https://github.com/NOVOLAND749/SHAPTrack).

## Results

### Genomic feature pre-selection and model performance

In nested CV, the inner-CV R² increased steadily with the number of pre-selected SNPs, from 0.066 at *k* = 500 to 0.127 at *k* = 5,000 (**Figure 2A**). Because the curve was not flat within one standard deviation, the pre-specified rule selected *k* = 5,000, which was also the best value in all three outer folds; the outer-fold R² was 0.098 (range 0.096–0.101).

**Figure 2.**
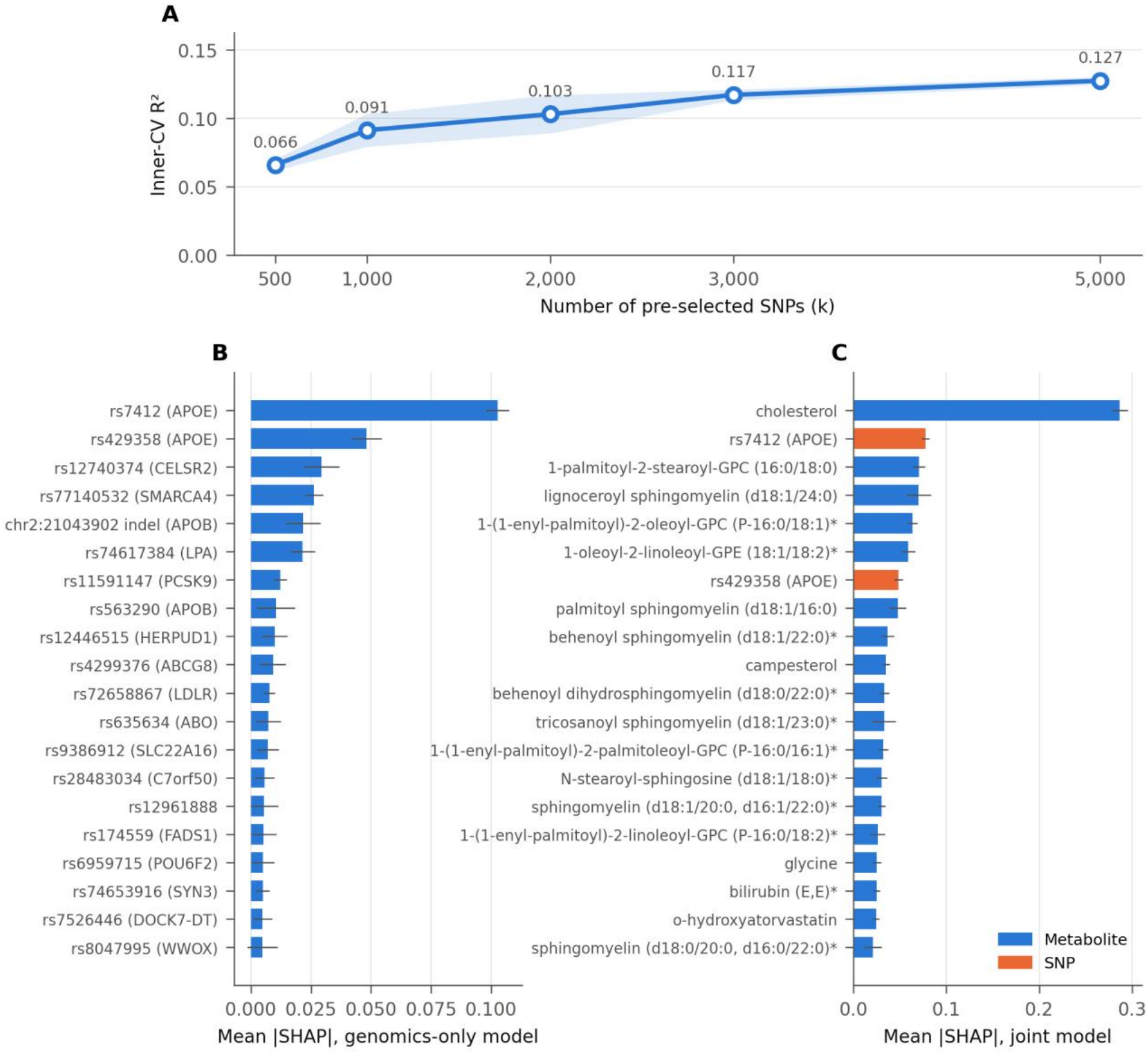
Nested cross-validation performance and SHAP-based feature importance for LDL cholesterol prediction. (A) Inner-CV mean R² (averaged over the three outer folds) as a function of the number of pre-selected SNPs (k). Shading indicates ±1 standard deviation. (B) The 20 most important features of the genomics-only model and (C) of the joint multi-omics model, ranked by mean absolute SHAP value averaged over the 20 data splits; error bars show the standard deviation across splits. SNPs are labeled by rsID and overlapping or nearest gene. SHAP, SHapley Additive exPlanations; SNP, single-nucleotide polymorphism; CV, cross-validation.

Across the 20 splits, the genomics-only model explained 12.3% of the variance in covariate-adjusted LDL-C on held-out data (mean R² = 0.123; range 0.105–0.132). For context, the heritability of LDL-C estimated from whole-genome sequencing (WGS) data is approximately 20%^12^. Incorporating metabolomic features increased the explained variance to 63.4% (R² = 0.634; range 0.621–0.650). This large increase largely reflects metabolites that are constituents of lipoprotein particles: cholesterol measured on the metabolomic platform was the most important feature of the joint model.

### Top predictive features for LDL-C

In the genomics-only model, the two *APOE* variants rs7412 and rs429358 were the most important features, followed by variants at *CELSR2* (rs12740374), the *LDLR–SMARCA4* region (rs77140532), *APOB* (an indel at chr2:21,043,902 and rs563290), *LPA* (rs74617384) and *PCSK9* (rs11591147) (**Figure 2B**). In the joint multi-omics model, metabolites accounted for 56% of the total importance and 18 of the top 20 features. The leading metabolites were *cholesterol*, *1-palmitoyl-2-stearoyl-GPC (16:0/18:0)* and *lignoceroyl sphingomyelin (d18:1/24:0)* (**Figure 2C**). Notably, *APOE* variants rs7412 and rs429358 remained among the top 10 features of the joint model, indicating that their predictive contributions were not absorbed by the added metabolites.

### Importance dynamics after metabolomic integration

When metabolites were added, most pre-selected SNPs lost nearly all of their importance. Among the SNPs used by the genomics-only model, the median SNP retained 6.3% of its genomics-only importance (median over splits; range 4.8%–7.9%), consistent with many pre-selected SNPs carrying chance associations that were replaced by metabolites in the joint model. Established loci behaved differently. Of the 473 established SNPs in the SNP set, 88 were pre-selected in at least half of the splits, and their median retention was 48% (interquartile range 19%–76%) (**Figure 3A**).

**Figure 3.**
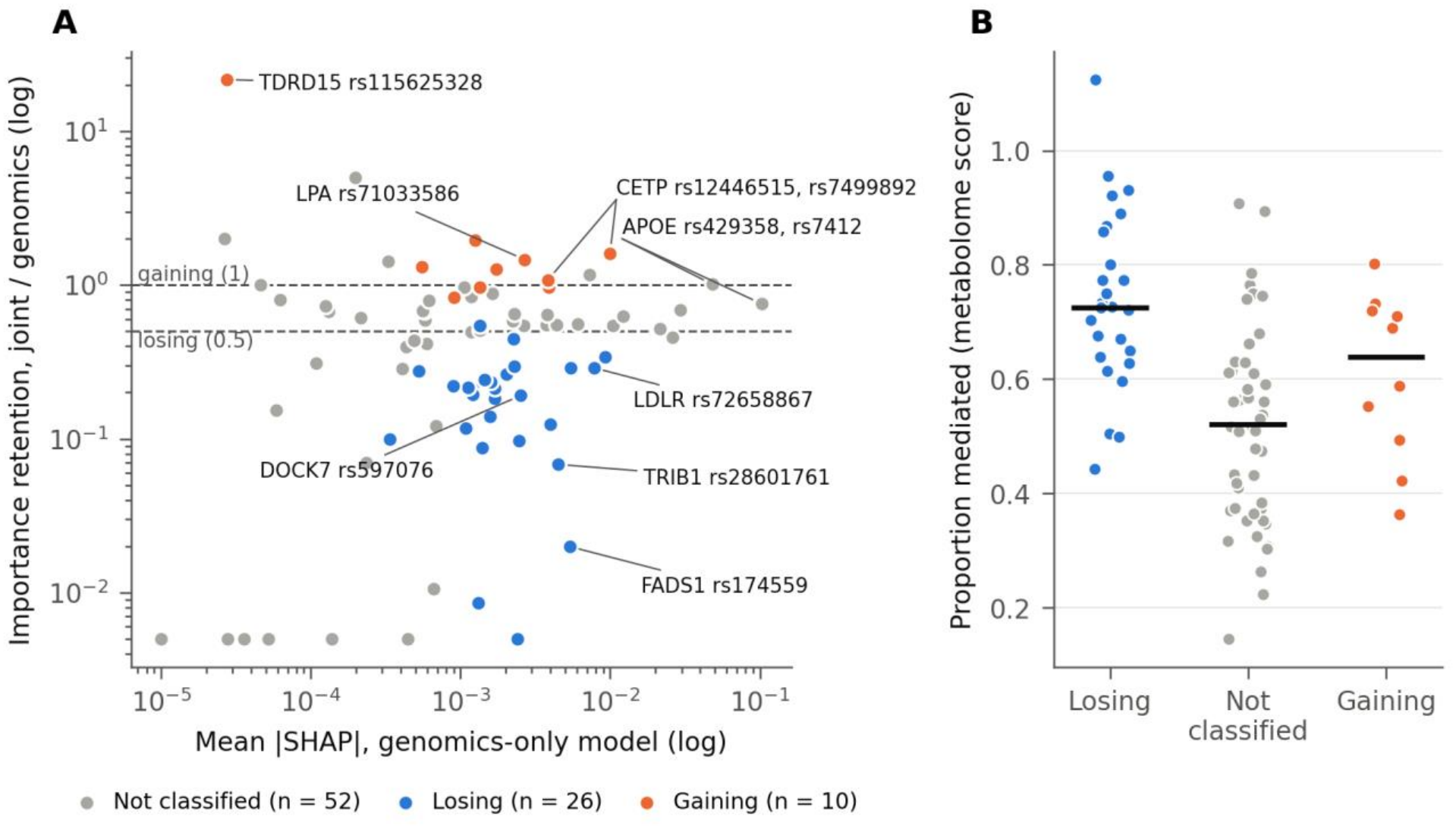
Importance retention of established LDL-C SNPs. (A) Mean genomics-only importance (mean absolute SHAP value) and importance retention (joint-model importance divided by genomics-only importance, derived from the mean importance share over splits) for the 88 SNPs at genome-wide significance in GLGC that were pre-selected in at least 10 of the 20 splits. Dashed lines mark the losing (0.5) and gaining (1) thresholds; classification used the per-split labels and required the same label in at least 50% of the splits in which a SNP was selected. Values outside the axis range are shown at the axis limits. (B) Proportion of each SNP’s total effect on LDL-C mediated by the cross-fitted metabolomic score, by SHAPTrack class; horizontal bars show medians. GLGC, Global Lipids Genetics Consortium; LDL-C, low-density lipoprotein cholesterol; SHAP, SHapley Additive exPlanations; SNP, single-nucleotide polymorphism.

With the share-based rule, 407 SNPs were classified as losing importance SNPs: 26 were established, 28 suggestive and 327 unsupported in GLGC, and 26 could not be matched to a GLGC record. Twenty SNPs were classified as gaining importance SNPs: 10 were established, 1 suggestive and 9 unsupported. The losing label was therefore common in every category (30% of the 88 eligible established SNPs, 49% of the 57 suggestive SNPs and 43% of the 769 unsupported SNPs), whereas the gaining label was rare (11%, 2% and 1%). This observation is consistent with previous findings that the heritability of LDL-C is mainly driven by genetic marginal effects while G×Es only explain moderate heritability^33^. The analyses below focus on the established SNPs (Tables 1 and 2), for which an effect on LDL-C is known. In sensitivity analyses of the established SNPs, 32 were classified as losing with the less strict losing threshold, and 15 as losing and 5 as gaining with the alternative early-stopping scheme. Of the 28 suggestive losing SNPs, only 3 had a consistent mediator passing Bonferroni correction (one each), so outside established loci the losing label was weakly supported by mediation evidence (Table S1).

**Table 1.**
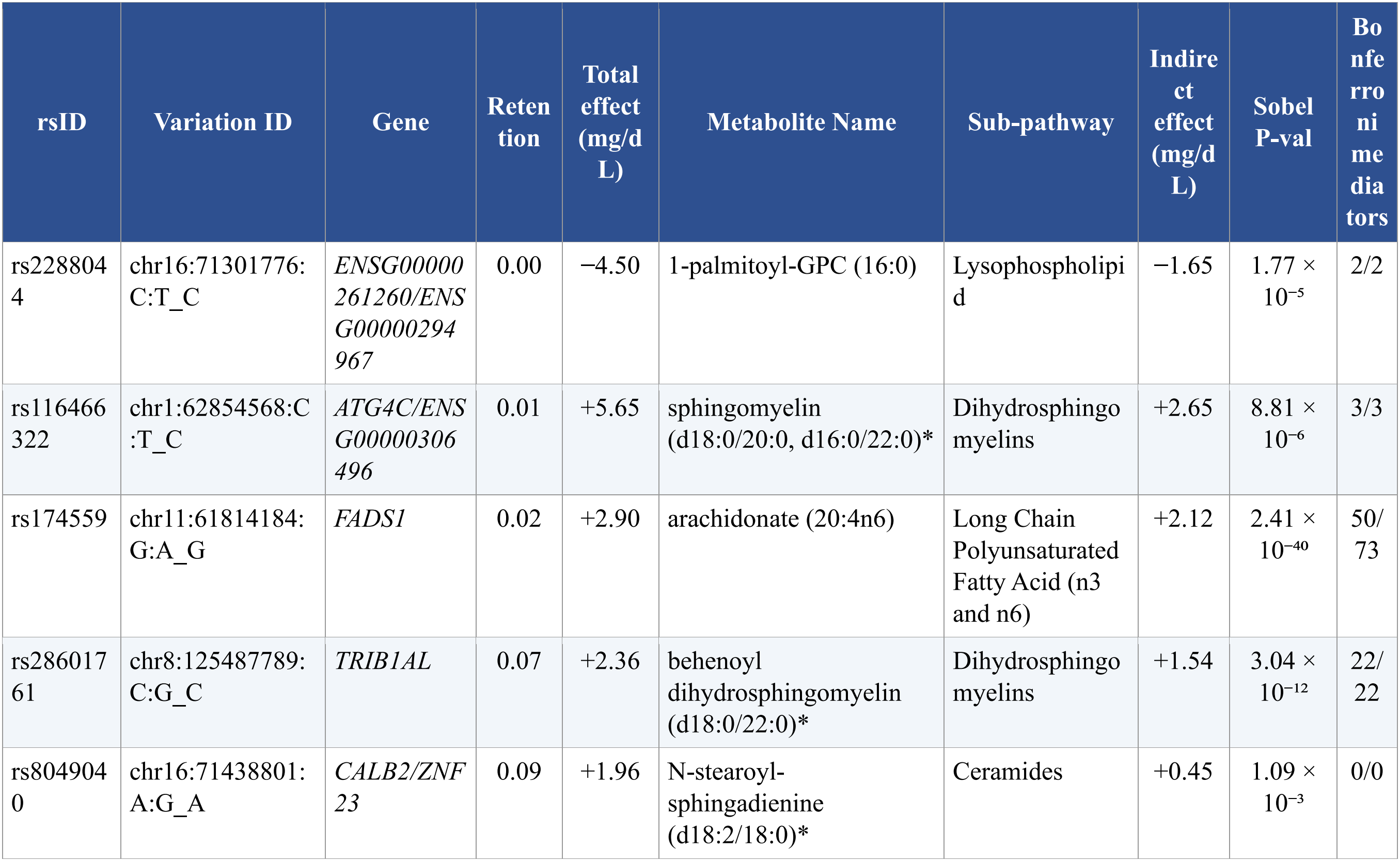
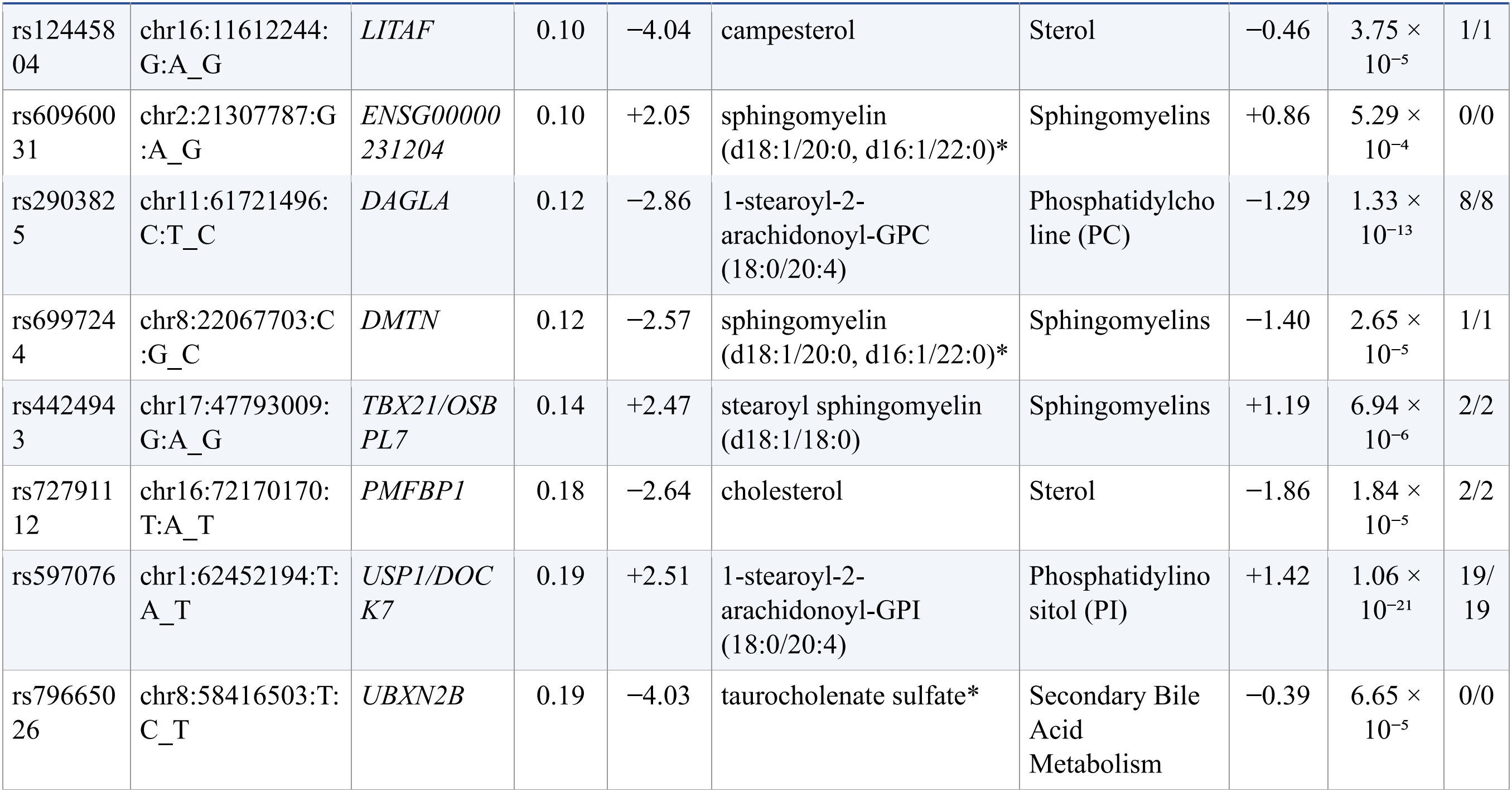
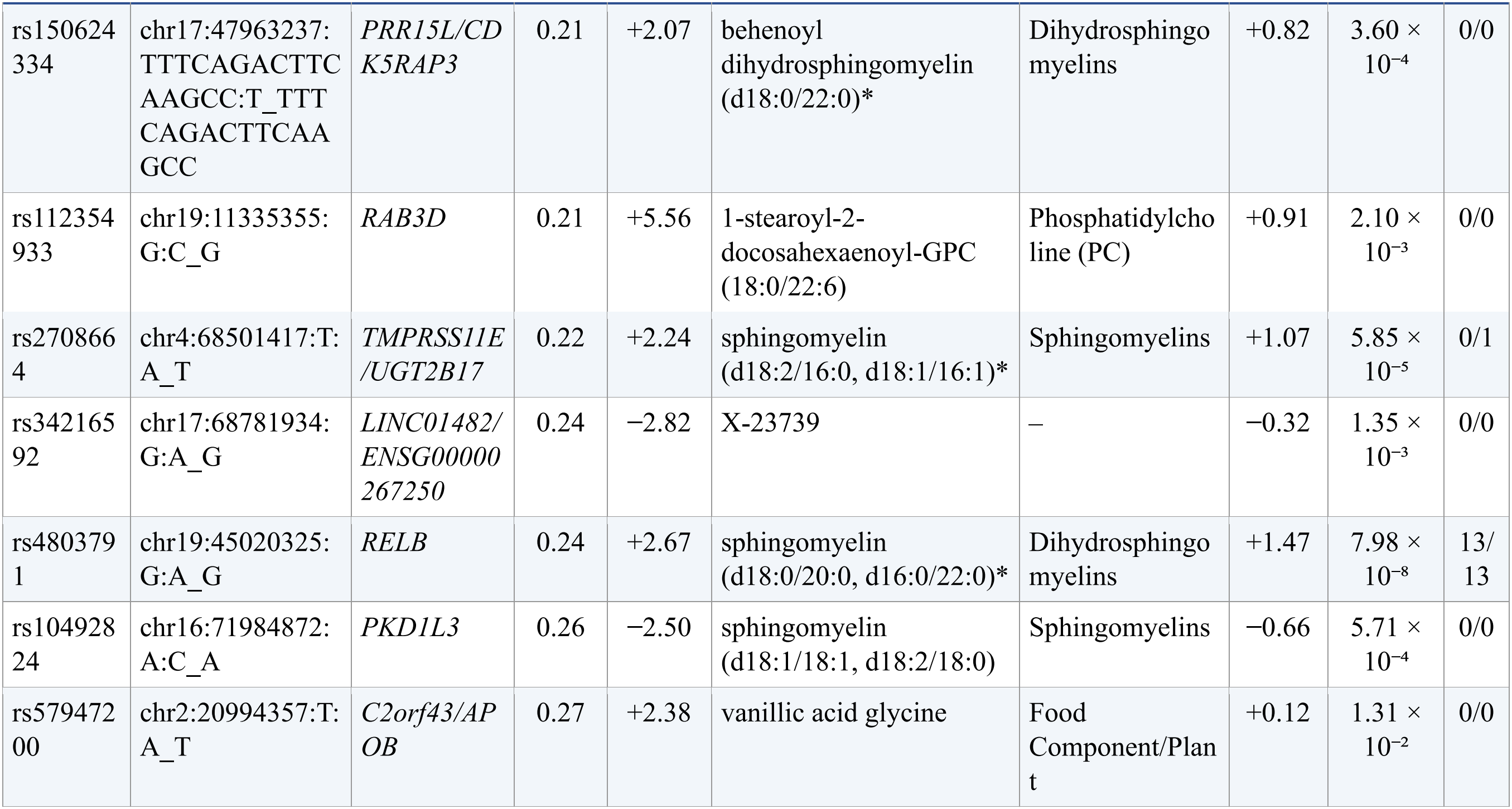
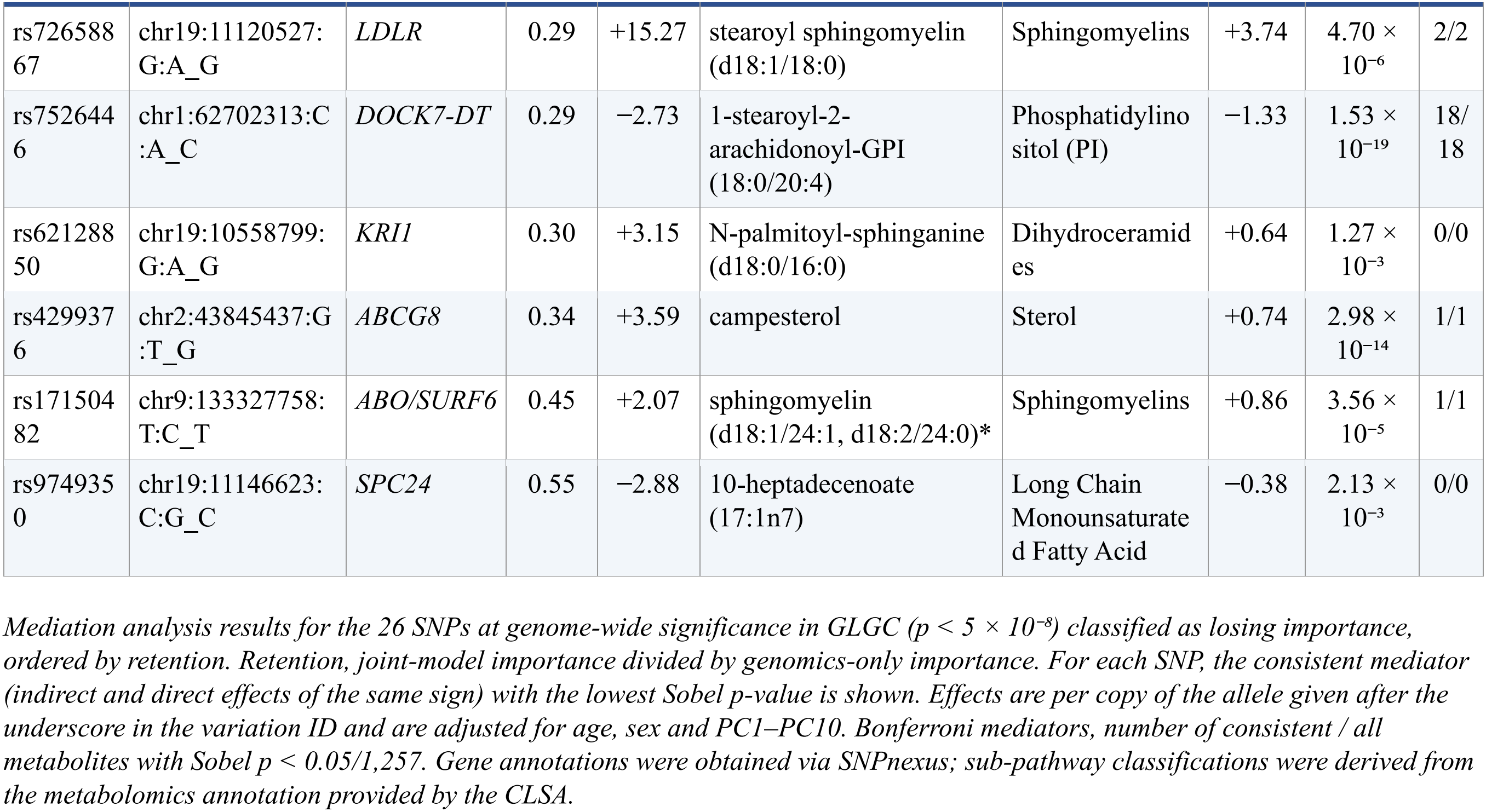
Mediation analysis for losing-importance SNPs: SNP–metabolite associations with Sobel p-values.

**Table 2.** Suppression and interaction analysis for gaining-importance SNPs.

| **rsID** | **Variation ID** | **Gene** | **Retention** | **Suppressor metabolites (n)** | **Metabolite Name** | **Sub-pathway** | **Coef** | **P-val** | **FDR q** | **Robust P-val (HC3)** |
|---|---|---|---|---|---|---|---|---|---|---|
| **GLGC genome-wide significant (p < 5 × 10<sup>−8</sup>)** |  |  |  |  |  |  |  |  |  |  |
| rs12446515† | chr16:56953103:C:T_C | *HERPUD1/CETP* | 1.61 | 11 | sphingomyelin (d18:1/20:2, d18:2/20:1, d16:1/22:2)* | Sphingomyelins | +2.56 | 1.81 × 10<sup>−6</sup> | 0.0075 | 7.42 × 10<sup>−6</sup> |
| rs7246100† | chr19:44932990:T:C_T | *APOC1P1/APOC4* | 1.95 | 0 | carboxyibuprofen glucuronide* | Drug - Analgesics, Anesthetics | +1.72 | 2.24 × 10<sup>−3</sup> | 0.34 | – |
| rs71033586 | chr6:160654352:AC:A_AC | *LPA* | 1.46 | 0 | glucose | Glycolysis, Gluconeogenesis, and Pyruvate Metabolism | −8.28 | 1.72 × 10<sup>−7</sup> | 0.0022 | 1.21 × 10<sup>−3</sup> |
| rs115625328 | chr2:21154759:C:G_C | *TDRD15/ENSG00000271629* | 21.68 | 0 | X-25957 | – | +9.52 | 3.91 × 10<sup>−3</sup> | 0.41 | – |
| rs13301187 | chr9:75453136:C:A_C | *OSTF1/PCSK5* | 1.26 | 0 | X-23678 | – | +2.11 | 1.64 × 10<sup>−3</sup> | 0.31 | – |
| rs34232196 | chr1:55023869:C:T_C | *BSND/PCSK9* | 0.97 | 0 | 1-stearoyl-2-oleoyl-GPS (18:0/18:1) | Phosphatidylserine (PS) | +1.92 | 1.45 × 10<sup>−3</sup> | 0.29 | – |
| rs41279633 | chr7:44541277:G:T_G | *NPC1L1* | 1.31 | 0 | N2-acetyl,N6-methyllysine | Lysine Metabolism | −2.46 | 4.93 × 10<sup>−4</sup> | 0.17 | – |
| rs7499892 | chr16:56972678:C:T_C | *CETP* | 1.08 | 6 | sphingomyelin (d18:1/22:1, d18:2/22:0, d16:1/24:1)* | Sphingomyelins | −3.04 | 4.20 × 10<sup>−7</sup> | 0.0026 | 6.38 × 10<sup>−6</sup> |
| rs6905073 | chr6:160646860:G:T_G | *LPA* | 0.97 | 0 | X-12906 | – | +1.58 | 2.61 × 10<sup>−3</sup> | 0.35 | – |
| rs11669202 | chr19:10996114:T:C_T | *SMARCA4* | 0.83 | 0 | 3-ethylcatechol sulfate (1) | Food Component/Plant | +1.84 | 5.81 × 10<sup>−4</sup> | 0.18 | – |
| **Suggestive in GLGC (5 × 10<sup>−8</sup> ≤ p < 0.05)** |  |  |  |  |  |  |  |  |  |  |
| rs35685245 | chr17:27608341:C:T_C | *KSR1* | 1.21 | 0 | 5-acetylamino-6-formylamino-3-methyluracil | Xanthine Metabolism | +2.43 | 1.17 × 10<sup>−3</sup> | 0.97 | – |
| **Not supported by GLGC (p ≥ 0.05)** |  |  |  |  |  |  |  |  |  |  |
| rs149098580 | chr6:164940251:A:C_A | *ENSG00000309021/ENSG00000287877* | 11.44 | 0 | N-acetylputrescine | Polyamine Metabolism | +7.78 | 3.62 × 10<sup>−4</sup> | 0.59 | – |
| rs78331905 | chr2:53247363:G:A_G | *ENSG00000228033/ENSG00000251942* | 3.58 | 0 | docosatrienoate (22:3n3) | Long Chain Polyunsaturated Fatty Acid (n3 and n6) | −3.41 | 5.75 × 10<sup>−4</sup> | 0.59 | – |
| rs183162541 | chr1:177988429:G:T_G | *CRYZL2P-SEC16B* | 2.69 | 0 | ornithine | Urea cycle; Arginine and Proline Metabolism | +9.73 | 1.20 × 10<sup>−4</sup> | 0.59 | – |
| rs34347830 | chr19:18185220:G:T_G | *IFI30/MPV17L2* | 3.75 | 0 | adrenate (22:4n6) | Long Chain Polyunsaturated Fatty Acid (n3 and n6) | +3.63 | 1.51 × 10<sup>−3</sup> | 0.59 | – |
| rs112734129 | chr17:10764898:A:T_A | *TMEM220-AS1/ENSG00000264016* | 3.25 | 0 | catechol glucuronide | Tyrosine Metabolism | +2.85 | 4.32 × 10<sup>−4</sup> | 0.59 | – |
| rs79840329 | chr18:75902893:C:A_C | *SMIM21/LOC339298* | 1.86 | 0 | gluconate | Food Component/Plant | −4.33 | 1.38 × 10<sup>−3</sup> | 0.59 | – |
| rs11489218 | chr7:159161907:T:G_T | – | 1.60 | 0 | X-13658 | – | −1.83 | 1.93 × 10<sup>−3</sup> | 0.59 | – |
| rs9388282 | chr6:123754383:C:T_C | *TRDN/NKAIN2* | 1.52 | 0 | X-13844 | – | −3.48 | 5.71 × 10<sup>−5</sup> | 0.59 | – |
| rs61771823 | chr1:87866563:C:G_C | *LOC100505768/LOC101927891* | 1.36 | 0 | 1-palmitoleoyl-GPC (16:1)* | Lysophospholipid | +3.83 | 8.12 × 10<sup>−4</sup> | 0.59 | – |

*Results for the SNPs classified as gaining importance, by GLGC support and ordered by stability and retention within each group: 10 SNPs at genome-wide significance in GLGC (p < 5 × 10<sup>−8</sup>), 1 suggestive SNP (5 × 10<sup>−8</sup> ≤ p < 0.05) and 9 SNPs not supported by GLGC (p ≥ 0.05). Stability, fraction of the splits in which the SNP was selected that labeled it gaining (splits gaining / splits selected); the required stability was 0.50 for SNPs at genome-wide significance in GLGC and 0.70 for the other SNPs. † SNPs at genome-wide significance that also reach a stability of 0.70. GLGC P, LDL-C p-value in GLGC. Retention, joint-model importance divided by genomics-only importance. Suppressor metabolites, number of metabolites with Sobel p < 0.05/1,257 whose indirect effect is opposite in sign to the direct effect, with |c′| > |c|. For each SNP, the metabolite with the most significant interaction (lowest p-value) is shown, with the interaction coefficient β<sub>3</sub> (mg/dL per allele per SD of log metabolite), its p-value, the Benjamini–Hochberg FDR q-value computed within each group and, for interactions passing Bonferroni correction (p < 0.05/1,257), the p-value with HC3 standard errors. Gene annotations were obtained via SNPnexus; sub-pathway classifications were derived from the metabolomics annotation provided by the CLSA.*

Importance retention agreed with the mediation estimates obtained independently by OLS for the losing label. Losing SNPs had a larger proportion of their total effect mediated by the metabolomic score than the other established SNPs (median 73% vs 53%; Mann–Whitney p = 4.7 × 10^−6^; **Figure 3B**) and more often had at least one consistent mediator passing Bonferroni correction (15 of 26 [58%] vs 19 of 62 [31%]; Fisher’s exact p = 0.030). Gaining SNPs did not differ from the other established SNPs in the proportion mediated (median 64% vs 59%; p = 0.79), and 2 of the 10 had a suppressor metabolite, compared with 5 of the other 78 (p = 0.18).

### Mediation analysis for losing-importance SNPs

For the 26 losing importance SNPs that were associated with LDL-C at genome-wide significance level in GLGC (**Table 1**), fifteen had at least one consistent mediator passing Bonferroni correction, and the mediators were almost exclusively lipids: phosphatidylcholines, sphingomyelins, lysophospholipids, phosphatidylinositols and dihydrosphingomyelins.

The strongest mediation signals were at the *FADS1*-*FADS2* locus. *FADS1* variant rs174559 retained 2% of its genomics-only importance, and 50 metabolites significantly mediated its effect after Bonferroni correction. Its total effect on LDL-C (+2.90 mg/dL per allele) ran through arachidonate-containing phospholipids (*1-palmitoyl-2-arachidonoyl-GPC [16:0/20:4n6]*: indirect effect +5.17 mg/dL, Sobel p = 1.4 × 10⁻⁸⁵) and free *arachidonate (20:4n6)* (indirect effect +2.12 mg/dL, p = 2.4 × 10⁻⁴⁰), and in the opposite direction through lipids containing dihomo-γ-linolenic acid (*1-palmitoyl-2-dihomo-linolenoyl-GPC*: indirect effect −3.26 mg/dL, p = 5.1 × 10⁻⁶⁰). The metabolomic score mediated 112% of the total effect, the 99th percentile among all LDL-C-associated SNPs, indicating that the association of this locus with LDL-C was entirely carried by metabolites, through product and substrate lipids of the Δ5-desaturase step with opposite effects. *FADS1* encodes the rate-limiting Δ5-desaturase that converts dihomo-γ-linolenic acid to arachidonic acid, and variants in the FADS cluster regulate *FADS1* expression and the Δ5-desaturase step.^22,23^ A second losing importance SNP in the region, rs2903825 near *DAGLA*, was mediated by *1-stearoyl-2-arachidonoyl-GPC (18:0/20:4)* (Sobel p = 1.3 × 10⁻¹³).

Among the 327 losing importance SNPs with p > 0.05 in GLGC, 36 (11%) had a consistent mediator passing Bonferroni correction, compared with 29 of the 442 other unsupported eligible SNPs (6.6%; Fisher’s exact p = 0.035) (Table S2). More importantly, 25 of the SNPs are mapped to genes that are biologically relevant to lipid metabolism with experimental evidence, and 12 of them (*HAAO*, *TSC22D1*, *GPR180*, *MYO5B*, *NCOR2*, *DIP2C*, *PXDNL*, *NRIP1*, *PDIA6*, *FHIT*, *TFAP2B*, and *PLCB4*) are directly related to LDL-C metabolism. Such findings highlight the gain of power by integrating multi-omics information to discover lipid-related genes. *TRIB1* rs28601761 (22 significant mediators; *strongest behenoyl dihydrosphingomyelin [d18:0/22:0]*, Sobel p = 3.0 × 10⁻¹²; 93% mediated by the metabolomic score) and two common SNPs at the *DOCK7* locus, which harbors *ANGPTL3* (rs597076 and rs7526446; 19 and 18 consistent mediators; strongest *1-stearoyl-2-arachidonoyl-GPI [18:0/20:4]*, p = 1.1 × 10⁻²¹ and 1.5 × 10⁻¹⁹), showed broad mediation through phospholipids and sphingolipids. A third, low-frequency SNP at this locus, rs116466322 near *ATG4C* (MAF 3.8%), had three consistent mediators. The low-frequency *LDLR* variant rs72658867 (MAF 1.5%; total effect +15.3 mg/dL per allele) was partly mediated by sphingomyelins (*stearoyl sphingomyelin [d18:1/18:0]*: indirect effect +3.74 mg/dL, p = 4.7 × 10⁻⁶). Three further losing SNPs lay within 0.6 Mb of *LDLR* (rs62128850, rs9749350 and rs112354933), none with a consistent mediator, and one lay near *APOE-APOC1* (rs4803791, with 13 consistent mediators). The *ABCG8* variant rs4299376 was mediated by *campesterol* (indirect effect +0.74 mg/dL, p = 3.0 × 10⁻¹⁴), a plant sterol whose intestinal absorption and biliary excretion are controlled by the *ABCG5*/*ABCG8* transporter^34^; campesterol was also the only consistent mediator of *LITAF* rs12445804 (p = 3.8 × 10⁻⁵, just below the Bonferroni threshold). Four losing SNPs lay within 0.9 Mb on chromosome 16q22 (71.3–72.2 Mb; *CALB2*, *PKD1L3*, *PMFBP1*), two of them with consistent mediators, and two lay at the *APOB* locus (rs57947200 and rs60960031), neither with a consistent mediator. Eleven losing SNPs had no consistent mediator at Bonferroni significance.

### Masked effects and gene–metabolite interactions among gaining-importance SNPs

Ten established SNPs gained importance in the joint model (**Table 2**). In mediation analyses for masked effects, variants in the *CETP* region showed clear counteracting pathways regulating LDL-C. *CETP* variant rs12446515 retained 161% of its genomics-only importance and was labeled gaining importance in 18 of the 20 splits in which it was selected. Its total effect on LDL-C (+3.43 mg/dL per allele) was the net of a larger direct effect and opposite indirect effects through 11 suppressor metabolites passing Bonferroni correction, mostly plasmalogens and phosphatidylcholines (*1-(1-enyl-palmitoyl)-2-palmitoyl-GPC [P-16:0/16:0]*: indirect effect −1.12 mg/dL, direct effect +4.56 mg/dL, Sobel p = 1.2 × 10^−17^). A second SNP in the region, rs7499892, showed a mirror pattern through the same plasmalogen (total effect −2.66, indirect +0.93 and direct −3.60 mg/dL; p = 7.7 × 10⁻¹⁰; 6 suppressors). Accounting for these metabolites therefore uncovers a larger genetic effect, consistent with the increased importance of both SNPs in the joint model.

Two gaining importance loci (*CETP* and *LPA*) with established roles in LDL-C also interacted with metabolites: as shown in Table S3, *CETP* variant rs7499892 interacted with four sphingomyelins at Bonferroni significance. The strongest interaction, with *sphingomyelin (d18:1/22:1, d18:2/22:0, d16:1/24:1)* (β3 = −3.04 mg/dL per allele per SD; p = 4.2 × 10⁻⁷; FDR q = 0.003), remained significant with HC3 standard errors (p = 6.4 × 10⁻⁶) and with covariate interaction terms (p = 3.4 × 10⁻⁷), but was attenuated after excluding extreme metabolite values (p = 1.2 × 10⁻⁴). The other *CETP* variant rs12446515 interacted with five lipids, including two sphingomyelins, a ceramide phosphoethanolamine and two phosphatidylinositol species (p = 1.8 × 10⁻⁶ to 3.8 × 10⁻⁵; FDR q = 0.008 to 0.047); and three of these interactions remained below the Bonferroni threshold with HC3 standard errors (p = 7.4 × 10⁻⁶ to 3.4 × 10⁻⁵), and none after excluding extreme metabolite values (p = 1.1 × 10⁻⁴ to 1.5 × 10⁻³). *LPA* variant rs71033586 (MAF 2.1%) interacted with glucose (*β*_3_ = −8.28; p = 1.7 × 10^−7^; FDR q = 0.002), but the interaction was not robust: the p-value was 1.2 × 10⁻³ with HC3 standard errors and 0.06 after excluding the 1% tails of the glucose distribution, indicating that it was driven by a small number of carriers with extreme glucose values.

The other gaining importance SNPs with established associations with LDL-C (rs7246100 near *APOC1*-*APOC4*, rs115625328 near *TDRD15*, rs13301187 near *PCSK5*, rs34232196 near *PCSK9*, rs41279633 in *NPC1L1*, rs6905073 in *LPA* and rs11669202 in *SMARCA4*) had no suppressor metabolite or interaction passing Bonferroni correction. However, nominally significant interactions warrant further investigation. For example, the *PCSK9* variant interacted with a piperine-derived glucuronide; experimental studies have shown that piperine induces hepatic low-density lipoprotein receptor (LDLR)^35^, while PCSK9 promotes hepatic LDLR degradation^36^. Similarly, 2-hydroxycarbamazepine, a metabolite of drug carbamazepine that lowers LDL-C through activating pregnane X receptor (PXR)^37^, and human and animal studies demonstrated that activation of PXR increased circulating PCSK9^38^. These interactions are reported as descriptive findings; their biological basis is unclear, and they require replication in independent cohorts.

Although the other 9 gaining importance SNPs were not supported by GLGC GWAS, seven of them are close to genes (*SEC16B rs183162541*, *ASB3-GPR75 rs78331905*, *QKI rs149098580*, *IFI30 rs34347830*, *PKN2 rs61771823*, *SMPDL3A-FABP7-SERINC1 rs9388282*, *VIPR2-ESYT2 rs11489218*) directly related to LDL-C or other lipid metabolism in experimental studies, and the follow-up analyses revealed biologically plausible interactions. For example, rs183162541 is an intronic variant at the *SEC16B* locus. *SEC16B* regulates hepatic very-low-density lipoprotein secretion and intestinal chylomicron production^39^ and hepatic *SEC16B* deficiency in mice substantially reduces circulating cholesterol and triglyceride concentrations^40^. *SEC16B* is also a lipid-responsive gene, and suppression of Sec16b dramatically reduces serum lipid levels in Ldlr null mice ^40^. Interestingly, four metabolites interacting with the *SEC16B* locus on LDL-C were polyunsaturated fatty acid-containing glycerophospholipids, including two docosahexaenoyl phosphatidylethanolamines, an arachidonoyl phosphatidylcholine, and an arachidonoyl phosphatidylinositol. Recent experimental studies demonstrated that *SEC16B* regulates hepatic VLDL secretion by facilitating intracellular lipoprotein trafficking and apoB lipidation^40^. Independently, LPCAT3-dependent production of arachidonoyl phospholipids has been shown to facilitate apoB lipidation and VLDL production^41^, whereas docosahexaenoic acid impairs VLDL maturation and promotes apoB degradation^42^. Furthermore, phosphatidylinositol-derived phosphoinositides participate in COPII-mediated endoplasmic reticulum export^43^. The convergence of these experimental findings on lipoprotein assembly and secretion provides a plausible biological basis for the observed relationships between *SEC16B*, circulating phospholipids, and LDL-C. Similarly, *GPR75* gene deficiency protects against hepatic lipid accumulation and impairs dietary lipid assimilation^44,45^. Several metabolites that interacted with the *GPR75* variant on LDL-C have biological functions that converge on GPR75-related metabolic pathways. Of particular interest, delta-CEHC, a terminal metabolite of vitamin E, is generated through a CYP4F2-initiated metabolic pathway^46^. CYP4F2 also catalyzes the formation of 20-hydroxyeicosatetraenoic acid (20-HETE), a proposed endogenous ligand of GPR75^47^. Experimental studies have demonstrated that vitamin E analogs inhibit 20-HETE production, potentially through competition for CYP4F2-mediated metabolism^48^. Furthermore, *GPR75* has been implicated in insulin signaling and glucose homeostasis, providing a plausible biological connection with glucose^49^. *QKI* acts as a transcriptional coactivator of SREBP2 and regulates cholesterol biosynthesis^50,51^. *QKI* variants interacted with 1,3,7-trimethylurate, a caffeine-related metabolite. Interestingly, caffeine suppresses SREBP2-mediated cholesterol synthesis^52^. *IFI30* has been experimentally shown to regulate macrophage lipid accumulation and foam cell formation^53^, whereas *VIPR2* mediates adipocyte lipolysis^54^. PKN2 regulates AMPK signaling and cellular lipid metabolism^55^. At the rs9388282 locus, SMPDL3A is the cholesterol-responsive LXR target and cholesterol loading in macrophages increases expression and secretion of this gene^56,57^, FABP7 regulates fatty acid transport and lipid droplet accumulation^58^, and SERINC1 facilitates serine incorporation into phosphatidylserine and sphingolipids^59^. Collectively, these findings provide biological support for the identified loci, although additional fine-mapping and functional studies are needed to establish the causal genes and their specific contributions to circulating LDL-C concentrations.

## Discussion

In this study, we developed SHAPTrack, a two-stage explainable machine learning framework that prioritizes mediated and masked genetic effects by tracking how much SHAP-based importance each SNP retains when metabolomic data are added. Applied to genomic and metabolomic data from 8,953 CLSA participants, with all outcome-dependent steps confined to training data and results aggregated over 20 data splits, this approach discovered important pathways through which established loci regulate LDL-C, novel genes that were missed by conventional GWAS but showed relevance to lipid metabolism in functional studies, and important G×Es.

Two properties of the importance dynamics shaped the analysis. First, once metabolites entered the model, the typical pre-selected SNP retained less than 10% of its importance. Rank- or percentile-based criteria are dominated by this collapse: almost every SNP falls in rank, and a SNP can appear to gain importance simply by losing less than others. We therefore classified SNPs on an absolute scale, by the share of importance retained, with equal importance in both models as the reference. Second, outside established loci the losing label was not specific: only 3 of the 28 suggestive SNPs labeled as losing had a consistent mediator passing Bonferroni correction, one each, compared with 15 of the 26 established losing SNPs, and the label is expected for chance associations that the joint model replaces with metabolites. Likewise, the nine gaining SNPs without GLGC support had no suppressor metabolite and no interaction passing FDR control; four had a MAF below 5%, and two had retention ratios above 7, which are unstable when genomics-only importance is small. Restricting the classification to loci with an established LDL-C effect, as we did, or to loci replicated in an independent sample, is therefore necessary for either label to carry mechanistic information.

A key strength of SHAPTrack is its computational scalability. Testing all SNP-metabolite pairs in our dataset would require over 70 million individual tests. Our approach instead uses XGBoost to model the joint feature space and SHAP importance dynamics to prioritize a tractable set of candidates for targeted downstream analyses (∼ 36 SNPs and about 45,000 SNP-metabolite pairs), reducing the analytical burden by several orders of magnitude while retaining biological interpretability.

The framework is inherently modular and generalizable. Although we applied it here to genomics and metabolomics in the context of LDL-C, the same two-stage design, feature screening followed by importance dynamics comparison, can be readily extended to other omics combinations. The choice of XGBoost as the base learner is not prescriptive; any model compatible with SHAP-based interpretation could be substituted. Similarly, the approach is not restricted to cardiometabolic traits. Any heritable phenotype for which multi-omics data are available could be investigated using this framework to disentangle mediated from masked effects across biological layers.

Several limitations should be noted. First, candidate SNPs were selected by a GWAS conducted in the same participants; although every subsequent outcome-dependent step was confined to training data, this selection likely inflates the variance explained by the genomics-only model, and an externally derived SNP set would be preferable. Second, half of the SNPs had a MAF below 3.1%; importance and interaction estimates for low-frequency variants rest on few carriers, as illustrated by the *LPA* rs71033586-glucose interaction, and no imputation-quality filter was applied. Third, the CLSA participants in this analysis were of European ancestry, and the generalizability of our findings to other ancestral populations remains to be established. Fourth, the cross-sectional nature of the CLSA cohort precludes the establishment of temporal precedence, and the Baron–Kenny and OLS regression frameworks assume no unmeasured confounding, which may be violated in observational multi-omics data due to reverse causality, residual population stratification, or unobserved environmental influences; in particular, metabolites that are components of lipoproteins can act as proxies of the outcome rather than as mediators. Future studies incorporating longitudinal designs or Mendelian randomization approaches would strengthen the causal interpretation of the identified pathways. Finally, the metabolomic platform captures a defined panel of 1,257 metabolites, and biologically relevant mediators or interactors outside this panel would not be detected.

In conclusion, we present SHAPTrack, a scalable, interpretable, and generalizable framework for multi-omics integration that moves beyond prediction toward mechanistic prioritization. By tracking how much importance genetic variants retain when metabolomic data are added, this approach distinguishes metabolite-mediated from metabolite-masked genetic effects, with broad applicability to diverse phenotypes and omics modalities.

## Data and code availability

Individual-level CLSA genotype, metabolomic, and phenotype data are available to approved researchers through the CLSA data access process (see web resources). GLGC 2021 LDL-C summary statistics are publicly available (see web resources). The SHAPTrack code, including the analysis pipeline and tests, is available at https://github.com/NOVOLAND749/SHAPTrack.

## Acknowledgments

This research was made possible using the data/biospecimens collected by the Canadian Longitudinal Study on Aging (CLSA). Funding for the Canadian Longitudinal Study on Aging (CLSA) is provided by the Government of Canada through the Canadian Institutes of Health Research (CIHR) under grant reference: LSA 94473 and the Canada Foundation for Innovation, as well as the following provinces, Newfoundland, Nova Scotia, Quebec, Ontario, Manitoba, Alberta, and British Columbia. This research has been conducted using the CLSA dataset Comprehensive Baseline v7.1, Comprehensive Follow-up 1 v5.0, and Metabolomics v.2.0, under Application Number 2407001. The CLSA is led by Drs. Parminder Raina, Christina Wolfson and Susan Kirkland. The time and commitment of the participants to the CLSA study platform is gratefully acknowledged, without whom this research would not be possible.

## Web resources

CLSA data access, https://www.clsa-elcv.ca/data-access

GLGC 2021 summary statistics, http://csg.sph.umich.edu/willer/public/glgc-lipids2021/

PLINK 2.0, https://www.cog-genomics.org/plink/2.0/

scikit-learn, https://scikit-learn.org/

SHAP, https://github.com/shap/shap

SHAPTrack, https://github.com/NOVOLAND749/SHAPTrack

SNPnexus, https://www.snp-nexus.org/

statsmodels, https://www.statsmodels.org/

XGBoost, https://xgboost.readthedocs.io/

